# Multiomic profiling reveals an aging-like molecular state during killifish diapause II

**DOI:** 10.64898/2026.12.14.773931

**Authors:** Danila Voronov, Sezin Akkus, Irene Gravili, Debdas Paul, Alessandro Cellerino

## Abstract

*Nothobranchius furzeri* (Cyprinodontiformes) live in seasonal freshwater ponds that are dried out for most of the year. To survive this, these fish can arrest their embryonic development via diapause. Diapause II (DII) is a facultative developmental trajectory, its alternative trajectory is direct development (DD), and it can last up to multiple years. Time spent in DII does not affect the lifespan of the adult fish after hatching, yet what features of diapause allow the lifespan to remain unchanged and the relationship between diapause and aging are largely unknown. We combined RNA sequencing (RNA-seq) and reduced-representation bisulfite sequencing (RRBS) across embryonic development and early post-hatching life in the African turquoise killifish *N. furzeri* with published adult datasets to examine molecular similarities between diapause and aging. Using RNA-seq we looked at DEGs resulting from comparison of DII with DD and genes that follow monotonic trajectories after hatching. DII-associated expression changes were concordant with expression trajectories observed during early post-hatching maturation as well as in adult aging. We used RRBS data to identify DNA regions differentially methylated in DII and to update the methylomic aging clock models to predict the epigenetic age of DII and DD samples. DII shows increased methylation of the DNA regions and aging clocks models show that DII samples exhibit higher epigenetic age than DD and pre-hatch DIII samples. Together, these findings indicate an aging-like molecular state associated with DII that may be followed by its reversal at DII exit as development reactivates.

## Introduction

Life has evolved to colonize all available habitats despite extreme environmental conditions such as arctic temperatures (Castiglione *et al*., 2023; Nielsen *et al*., 2025), high pressure in the deep sea (Xu *et al*., 2025), lack of oxygen (Fagernes *et al*., 2017), aridity (Heimroth *et al*., 2021) and others. The Killifish *Nothobranchius furzeri* is an example of adaptations to such extreme environments. These fish live in seasonal freshwater ponds that are completely dried out for most of the year curtailing the survival of adult individuals (Cellerino, Valenzano and Reichard, 2016; Terzibasi Tozzini and Cellerino, 2020) (Fig 1 A). An enabling adaptation to these ephemeral conditions is the capacity to arrest embryonic development in a state of quiescence known as diapause, thereby delaying development to ensure fry hatching during favourable conditions when habitats are flooded. Diapause is coupled to metabolic rate reduction, remodelling of mitochondrial bioenergetics and depression of protein synthesis (Podrabsky and Hand, 2015; Sweet and Hu, 2025). It can occur in three developmental stages: during gastrulation (DI), during somitogenesis (DII) and before hatching (DIII). Each of these three diapauses is a facultative state and embryos can develop without pauses (direct development) for example in the presence of high temperatures (Markofsky and Matias, 1977). Since their habitats do not hold water for up to many months (Reichard and Polačik, 2019), in the wild killifish spend most of their lifetime in diapause, especially diapause II (Polačik *et al*., 2021), and, interestingly, the time spent in diapause does not affect the lifespan of the adult fish (Hu *et al*., 2020) (Fig 1 A). This stability of post-hatch lifespan may have following explanations: a) aging and associated molecular changes are suppressed during DII (resistance to aging), b) aging-associated molecular changes occur, but DII embryos are protected from their physiological consequences (resilience to aging) and c) aging-associated molecular signatures are erased post-diapause (rejuvenation). Understanding these mechanisms in diapausing embryos can be instrumental in designing strategies for anti-aging interventions.

**Figure 1.**
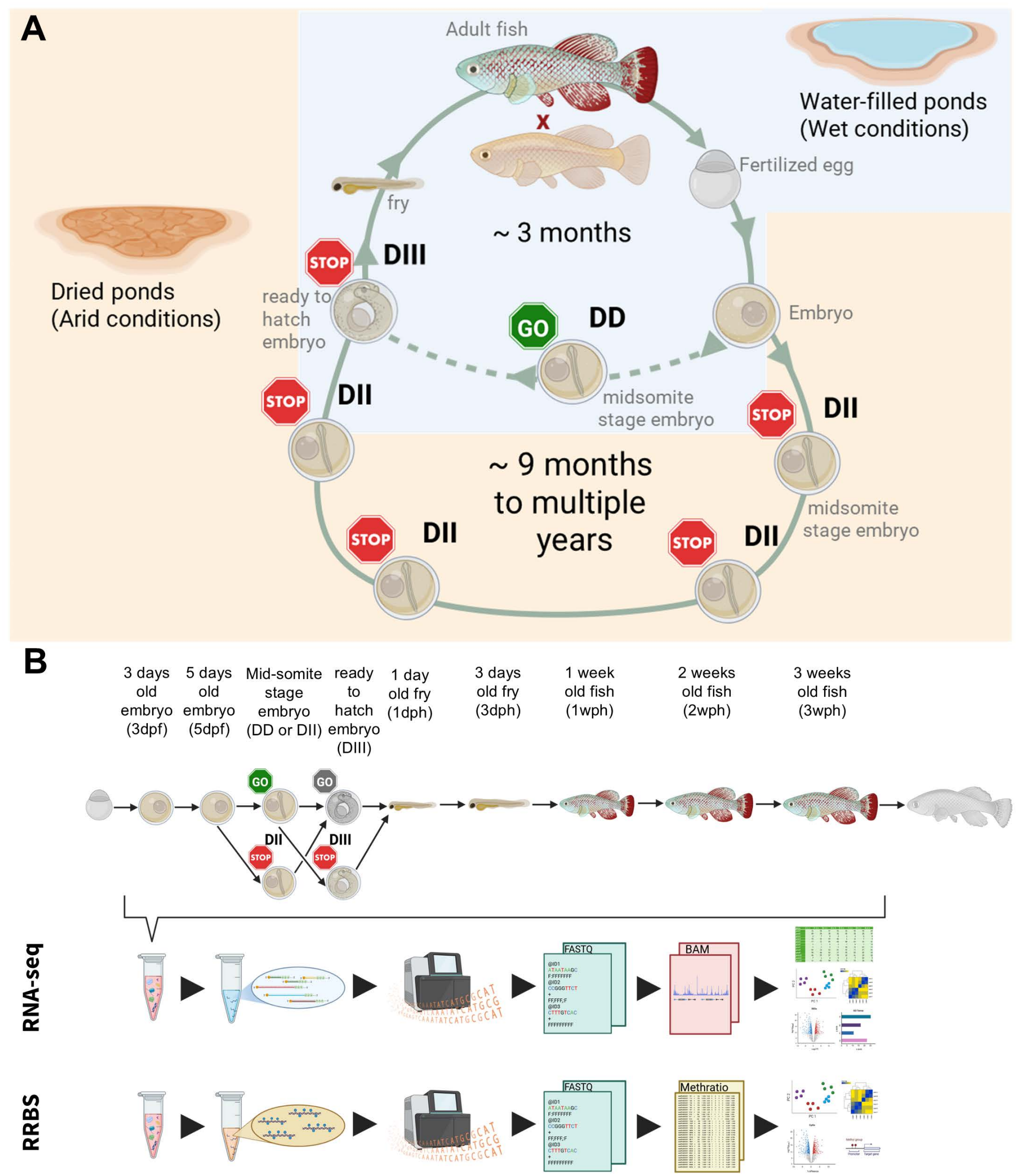
A. *N. furzeri* life cycle in the wild adapted from Cellerino *et al*. 2016. B. Sampling and processing scheme of *N. furzeri* timecourse RNA-seq and RRBS data. Figure created in BioRender (www.biorender.com).

*N. furzeri* adult lifespan is relatively short, reaching only a few months even in laboratory conditions (Terzibasi *et al*., 2008). Even though development is arrested during DII, recent studies suggest that it is a dynamic state, with regulation of several hundred genes depending on time in diapause (Hu *et al*., 2020). There is a significant overlap in gene regulation during diapause II and aging (Reichwald *et al*., 2015), suggesting that at least some molecular adaptations enabling diapause and survival in the potentially long unfavourable conditions have a pleiotropic effect during aging.

Similar convergence between diapause and aging has been observed in other experimental systems such as nematodes. *C. elegans* has a diapause-like facultative dauer larval state, which is also a state of developmental arrest activated by limited food supply (Cassada and Russell, 1975). The dauer larvae can survive for multiple months while the normal adult *C. elegans* life span is under three weeks. Reducing the insulin/IGF-1 signaling in *C. elegans* was shown to induce dauer-like phenotypes in *C. elegans* adults even under favourable conditions. Loss-of-function and knock-down mutants of the components of the insulin/IGF-1 signaling pathway, such as the *daf-2* mutant, exhibit extended adult lifespans. These long-lived daf-2 mutants show transcriptional similarities with the dauer larvae, thus the genes responsible for the dauer larva formation in *C. elegans* have an effect on lifespan (McElwee *et al*., 2004; Zhao *et al*., 2021). This lends to the hypothesis that also the genes involved in *N. furzeri* diapause have a pleiotropic effect in adult life that leads to the short lifespan exhibited by these fish. A prediction of this hypothesis is that aging and diapause II have shared molecular signatures at the level of gene regulation.

In recent years, transcriptomics and DNA methylation data were used as input to machine learning algorithms trained to predict biological age (aging clocks) (Horvath, 2013; Zoller *et al*., 2025; Tyshkovskiy *et al*., 2026) and can be used as an objective metric of biological age regulation during diapause and direct development. We leveraged the next generation sequencing (NGS) technologies to generate multiomic paired RNA expression and DNA methylation datasets spanning *N. furzeri* embryonic development and post-hatch life and applied our recently generated killifish aging clocks to investigate whether biological aging is halted during diapause or an aging signature is erased after diapause.

Overall, our data suggests that there are shared features of gene expression regulation between DII and post-hatch adult and aging samples, and that fish exhibit aging-like molecular signatures during diapause, which are no longer observed after exit from diapause II.

## Materials and Methods

### Animal husbandry

*Nothobranchius furzeri* fish (MZM-0410 strain) were bred and maintained in the fish facility of the Leibniz Institute on Aging – Fritz Lipmann Institute (Jena, Germany) as described in (Baumgart *et al*., 2014). *N. furzeri* embryos were collected by trained animal caretakers and put into a Petri dish filled with fresh tank water. Dead and mis-shaped eggs were removed, and the fertilized eggs were distributed individually into the wells of the round bottom 96 well plate containing 0.3 x Danieau’s medium (17 mM NaCl, 2 mM KCl, 0.12 mM MgSO_4_,1.8 mM Ca(NO_3_)_2_, 1.5 mM HEPES, pH 7.2). These plates were incubated at 28°C. Medium was changed and embryos were observed under a Zeiss Stereo Discovery.V12 microscope three times weekly. Embryos that passed diapause II were transferred to peat moss. Monitoring developmental progress continued until all embryos either reached diapause III or perished. Eggs were hatched in the fish facility and fish were monitored daily by FLI animal caretakers. Fish were euthanatized when they reached certain developmental stages. Euthanasia was performed by tricaine administration in water.

### Sample Collection

3 days-post-fertilization (dpf), 5 dpf, 8 dpf (recently pigmented embryos with darker eyes), 14 dpf (Diapause II - DII, still in mid-somite stage) and 30 dpf (ready to hatch, Diapause III) embryos were pooled into 2mL RNase-free microcentrifuge tubes. For transcriptome analysis, 10 embryos were pooled for each sample. For the RRBS, 3dpf and some of 5 dpf samples required pooling of 75 embryos, while the remaining samples were pooled using 10 embryos. 1 day-post-hatching (dph), 3 dph, 1 week-post-hatching (wph), 2 wph and 3 wph fish were sacrificed with 1 mg/mL tricaine. For 3dph and 5 dph samples, 5 fry were pooled per sample, whereas the rest of the samples consisted of a single fish. All samples were snap-frozen with liquid nitrogen and were kept at -80°C until they were processed.

### DNA isolation

DNA was isolated from snap-frozen fry/fish using the QIAamp® DNA Micro Kit (Qiagen) following the manufacturer’s protocol. The egg samples were crushed using mortar and pestle with liquid nitrogen, since the lysis with the kit is not enough to disrupt the chorion. Then, DNA extraction was the same with the other samples. Briefly, tissues were incubated with Buffer ATL and proteinase K to lyse the tissues and digest the proteins at 56°C 1000 rpm. Following lysis, Buffer AL and 100% ethanol was added and mixed. The lysate was moved to the QIAamp MinElute column and centrifuged to bind the DNA to the column. The columns were washed sequentially with Buffer AW1 and Buffer AW2, then centrifuged. A final centrifugation was performed to dry the membrane and DNA was eluted by applying 30 µL Buffer AE directly onto the membrane. After a 1-min incubation, DNA was collected by centrifugation at 20,000 × g for 1 min. NanoDrop 2000 (Thermo Scientific) was used to measure the DNA concentration with 1 μL of input DNA. dsDNA concentration and the distribution of DNA fragments was assessed using Quant-iT Picogreen dsDNA Assay (Thermo Scientific) and TapeStation 4200 (Agilent), respectively. Samples with a DNA Integrity Number (DIN) > 5.9 and containing at least 100 ng DNA in 8.5 µL were selected for downstream analysis. RRBS libraries were prepared at FLI by CF Next Generation Sequencing facility using the Ovation RRBS Methyl-Seq System with TrueMethyl oxBS (Tecan Genomics, Redwood City, CA, USA), following the manufacturer’s instructions. The genomic DNA was digested at 37 °C with MspI enzyme, which generates fragments from CpG-rich genomic regions. The resulting DNA fragments were ligated to methylated sequencing adapters. DNA was oxidized and treated with bisulfite to convert unmethylated cytosines to uracils. The converted DNA fragments were PCR-amplified to generate the final sequencing libraries. These libraries were sequenced on NovaSeq 6000 with S2 flowcell (Illumina) to get 100 bp single end reads.

### RNA extraction

RNA was extracted from snap-frozen samples using Qiazol lysis reagent (Qiagen Cat. N. 79306). Briefly, a single fresh RNase-free steel bead and 1 ml of cooled Trizol/Qiazol reagent was added to each tube. The samples were homogenized using the Qiagen TissueLyser II for three cycles of 1 minute at 30 Hz. After homogenization, 0.2 mL of chloroform were added per mL of Trizol and mixed. Samples were centrifuged at 20,000 x g for 15 minutes at 4°C for phase separation. The upper aqueous phase was carefully transferred to tubes with 1 µl GlycoBlue Coprecipitant (Thermo Scientific, Cat. N. AM9515) and 80 µl NaAc (2M; pH 4.0). Then mixed with 550 µl of isopropanol to precipitate RNA. Samples were centrifuged at 20,000 x g for 30 minutes at 4°C and washed twice with 80% EtOH. Tubes were centrifuged at 8,000 x g for 5 minutes at 4°C. RNA pellets were air-dried for 5 minutes and resuspended with 20 µl in nuclease-free water (Qiagen, Cat N. 129114). After a 5-minute incubation at 65°C, RNA concentration was measured using the NanoDrop 2000 (Thermo Scientific) and samples were stored at -80°C. After library synthesis the RNA samples were sequenced on MiSeq Nano flow cell (Illumina) as well as NovaSeq 6000 SP and S1 flowcells (Illumina) to obtain 100 bp single end reads.

### Transcriptomic data mapping

Quality of the RNAseq reads was assessed using FastQC v0.12.1 (Andrews, 2010). UMI sequences were added to the RNAseq R1 read names using UMI-tools extract v1.1.1 (Smith, Heger and Sudbery, 2017) to enable duplicate removal in later steps. Then adapters and low quality sequences were removed from the reads using trimmomatic v0.36 (Bolger, Lohse and Usadel, 2014) and a custom adapter sequence file: adapters_3tools.fa:2:30:10:6 SLIDINGWINDOW:3:25 MINLEN:25. Trimmed reads were then mapped onto the *N.furzeri* genome (Reichwald et al., 2015) using STAR v2.7.10a (Dobin *et al*., 2013) and -outSAMtype BAM SortedByCoordinate --outSAMmultNmax 1 --outSJfilterReads Unique --outSAMstrandField intronMotif --alignIntronMax 100000 --outFilterMismatchNoverLmax 0.04 settings to generate sorted bam files. The bam file was then indexed using samtools v1.19.2-23-g1a63877 (Li et al., 2009) and duplicated reads were removed from the bam files using UMI-tools dedup v1.1.1 (Smith, Heger and Sudbery, 2017). featureCounts v2.0.3 (Liao, Smyth and Shi, 2014) with -s 2 flag and the corresponding *N. furzeri* genome annotation (Reichwald *et al*., 2015) was used to obtain counts per gene. Counts from individual samples were then merged into a single file for downstream analyses.

### Transcriptomic data analysis

Downstream analyses of transcriptomic data were performed in R version 4.5 (R Core Team, 2025). Pair-wise differential expression analyses were performed using DEseq2 v1.48.2 (Love, Huber and Anders, 2014). Data was loaded using DESeqDataSetFromMatrix() with the stage of the sample as the design formula and then filtered to keep genes with at least 10 counts in at least 5 samples, DESeq() function was then used to obtain significantly differentially expressed genes with adjusted p-value cut-off of 0.05 and absolute value of log_2_ fold change cut-off of 0.58. The variance stabilized counts (using vst() function from DEseq2) were used for principal component analysis (PCA) using R function prcomp() using 500 most variable genes. To identify adult monotonically expressed genes, counts were filtered in the same way and only stages after hatching were kept and then used in ImpulseDE2 v0.99.10 (Fischer, Theis and Yosef, 2018). The software was run in case only mode, with identification of transiently expressed genes enabled. The number of days post hatching was used as time in the analysis. This identifies monotonic genes, and those with adjusted p-value of less than 0.05 were subset and their direction was determined by assessing whether vecSigmoidValue for each gene in the resulting R object is higher for the last stage or lower than for the lower stage. Same monotonicity analysis was performed for MZM-0410 JENage data (Baumgart et al., 2014, 2016) (NCBI GEO accession numbers GSE52462 and GSE66712) spanning from 5 to 39 weeks after hatching using all tissues. Overlap between pair-wise differentially expressed and monotonically expressed genes was then visualized using UpSetR v1.4.0 (Gehlenborg, 2015).

### Methylomic data mapping

RRBS data mapping was performed as described in Giannuzzi et al. (2024) with minor adjustments. Since the *N.furzeri* genome (Reichwald et al., 2015) was assembled using GRZ fish strain, a *N. furzeri* MZM-0410 genome reference was generated for aligning this data using the *N.furzeri* genome and the MZM-0410 variant vcf file (Reichwald *et al*., 2015) available at https://nfingb.leibniz-fli.de/ using GATK v4.2.1.0 (Van der Auwera and O’Connor, 2020). Dictionary file of the GRZ *N. furzeri* genome file was created using GATK CreateSequenceDictionary tool, then the vcf file was indexed using IndexFeatureFile and, finally, GATK FastaAlternateReferenceMaker tool was used to create the MZM-0410 variant of the genome fasta file. Prior to mapping, quality of the RRBS reads was assessed using FastQC v0.12.1 (Andrews, 2010) visualized using MultiQC v1.25.2 (Ewels *et al*., 2016). The reads were trimmed as described for above transcriptomic reads using trimmomatic v0.36 (Bolger, Lohse and Usadel, 2014), and UMI sequences were added to the read names using UMI-tools extract v1.1.1 (Smith, Heger and Sudbery, 2017) for duplicate removal. Then the reads were aligned to the *N.furzeri* MZM-0410 genome (Reichwald *et al*., 2015) using BSMAPz v1.1.3 (Xi and Li, 2009; Zynda, 2018) with seed size of 12. The resulting bam file was sorted and indexed using samtools v1.19.2-23-g1a63877 (Li *et al*., 2009). Duplicated reads were then removed using UMI-tools dedup v1.1.1 (Smith, Heger and Sudbery, 2017). Filtered bam files were used to obtain methylation ratios using methratio.py from BSMAPz v1.1.3 (Xi and Li, 2009; Zynda, 2018). These methylation ratio files were then filtered for CpG methylation pattern type and used for downstream analyses.

### Methylomic data analysis

Methylation ratio files for CpGs were used in methylKit v1.34.0 (Akalin *et al*., 2012) to perform differential methylation analysis. After loading, the data was filtered by coverage to remove CpGs with less than 10 counts as well as those having higher coverage than 99.9 percentile and coverage normalized. PCA with methylKit PCASamples() was used to detect outlier samples, which were then removed. To assess differential methylation of open chromatin regions, consensus ATAC-seq peaks (Singh et al., 2024) were assigned closest gene using HOMER v5.1 (Heinz *et al*., 2010) annotatePeaks.pl, imported into R. Methylation count values across ATAC-seq peaks were calculated using methylKit regionCounts(), and united to keep ATAC-seq peaks with coverage from all samples. Methylation ratios per peak was calculated percMethylation() function in the same package and divided by 100, and the median was calculated to plot median methylation per timepoint. To identify post-hatching monotonically methylated regions, samples were pre-processed in the same way, however only those after hatching were used. Spearman correlation coefficient between peaks and time after hatching in weeks was calculated using R cor.test (Best and Roberts, 1975), and p-value was adjusted using false discovery rate (FDR) (Benjamini and Hochberg, 1995) method, and only peaks with rho of over 0.7 and p-adjusted value less or equal to 0.05 were kept. Peaks with positive correlation coefficient passing the threshold were considered monotonically to increase methylation over time after hatching (hypermethylated), those with negative coefficient were considered to be monotonically hypomethylated with time. Methylation values for these peaks per timepoint were plotted to visualize and confirm detection of monotonically methylated peaks. For differential methylation peak region counts were used, differential analysis was performed using Chi-squared test using methylKit calculateDiffMeth(). Regions with at least 5% difference and q-value of less than 0.05 were considered significantly differentially methylated peaks.

### Building epigenetic clocks

The RRBS data was also used to build a methylomic clock. To do this, data from this study was complemented by data from previous work on *N. furzeri* epigenetic aging clocks in the lab by Gianucci et al. (Giannuzzi *et al*., 2024). Only post-hatching samples from both the RRBS dataset presented in this study and the Gianucci et al. public datasets were used for clock training. Outlier samples identified as described in the previous subsection were removed from the dataset. Then the filtered dataset including all posthatching samples was split into two parts using createDataPartition() in R v4.5 caret v7.0-1 package (Kuhn, 2008) to move 80% of the samples into the training set and 20% of the post-hatching samples into the test hold-out set. ATAC-seq peak (Singh *et al*., 2024) based clock, 1-kb window clock, CpG and CpG-based principal component (PC) based clocks were predicted. For all clocks repeated cross validation (repeatedcv) method with resampling iterations number (number) and number of sets of folds (repeats) values both equaling ten was used for train control.

For ATAC-seq peak clock, peaks with co-correlation among peaks of less than 0.7 were used to avoid redundancy. Using CpGassoc (cpg.assoc() function) v2.70 (Barfield et al., 2012) with false discovery rate (FDR) cut off of 0.05 association of remaining peaks with age was assessed, and top 79 significant peaks by effect size were used as features for clock training. The clock was predicted using an ensemble of caret methods including cubist, glmnet, svmRadial, rf, pls, gbm, knn and enet via caretList().

For the 1-kb window clock, genome tiles methylation values were generated using tileMethylCounts() in methylKit with win.size and step.size of 1000 and cov.bases of 1. Other pre-processing steps were performed in the same way as for ATAC-seq peak clock, however 89 most significant windows by FDR were used as features for model training. The same method ensemble as for ATAC-seq peak clock was also used to train the clock.

For CpG clocks, CPGs shared across all samples were used. Their association with age was assessed using CpGassoc v2.70 (Barfield *et al*., 2012) with false discovery rate (FDR) cut off of 0.05. Then top 142 CpGs by FDR were used to filter the train dataset to have only the selected CpGs. Caret train() function with elastic net (enet) method was selected to train the clock using weeks post-hatching as a target variable, tune length of 5 as well as center and scale as pre-processing functions.

For PC based clocks, all the CpGs from the training set passing 0.05 FDR threshold of age association according to CpGassoc were used for PCA analysis using prcomp() function in R v4.5. PCs that explain at least 95% of the cumulative variance were kept. This resulted in 57 PCs. The test hold-out dataset and embryonic sample data were projected onto these PCs using R predict() function. The training set PCs were used as input for the caret train() function with partial least squares (pls) method with time post hatching (in weeks) as a target variable and tune length of 5 to build an aging clock.

The resulting models were then tested on a hold-out set to assess their performance. Mean absolute error (MAE) on the test hold-out set and R^2^ values were calculated for each clock. The optimal number of features to use in each clock was determined by training on iteratively decreasing the feature set and selecting the feature number that resulted in lower MAE and higher R^2^ values.

The clocks were used to predict the epigenetic ages of diapause II (DII) and their mid-somite direct developing (DD) counterparts and other embryonic samples. The significance of the difference between DII and DD epigenetic age predictions was tested using a Welch Two Sample t-test (t.test() in R) for all the generated clocks.

### Gene Ontology Analyses

To enable gene ontology analyses, human homolog names were assigned to *N. furzeri* genes whenever possible. The *N. furzeri* genome annotation (Reichwald *et al*., 2015) and Ensembl v112 (Harrison *et al*., 2024) annotation of the same genome were converted to bed format using gtf2bed v2.4.40, bedtools v2.30.0 groupby was used ensure that all regions belonging to one gene are combined into one region. Then two annotation files were concatenated and bedtools merge was used to combine the two annotations and assign ensemble gene IDs to Reichwald et al. (2015) *N. furzeri* genome annotation gene IDs. Human gene names were then added to the N. furzeri genes via N. furzeri Ensembl gene IDs using Ensembl v112 BioMart (Harrison *et al*., 2024). Gene ontology analyses were performed using clusterProfiler v4.16.0 (Xu *et al*., 2024) with enrichGO function and org.Hs.eg.db v3.21.0 (Carlson, 2025) or using StringDB (Szklarczyk *et al*., 2023). All *N. furzeri* genes with human homologs were used as the universe for these analyses.

## Results

### Transcriptome analysis identifies similarities between DII and post-hatch age-dependent expression

We generated RNA-seq and RRBS datasets of embryonic stages (3 day post fertilization (dpf) embryo, 5 dpf embryo, midsomite stage, DII and DIII), fry (1 and 3 days post hatching (dph) fry) and adult stages (1, 2 and 3 week post hatching fish) (Fig 1 B).

Timecourse RNA-seq data was used to compare gene regulation during DII with age-dependent regulation after hatching until adulthood. Principal component analysis of this timecourse dataset reveals clustering of same-age samples along PC1 (78% of variance explained) with sample clusters exhibiting a progression from younger to older along this axis. Unsurprisingly, DIII samples cluster with post-hatch samples as they represent a fully developed fish right before hatching (Fig 2 A).

**Figure 2.**
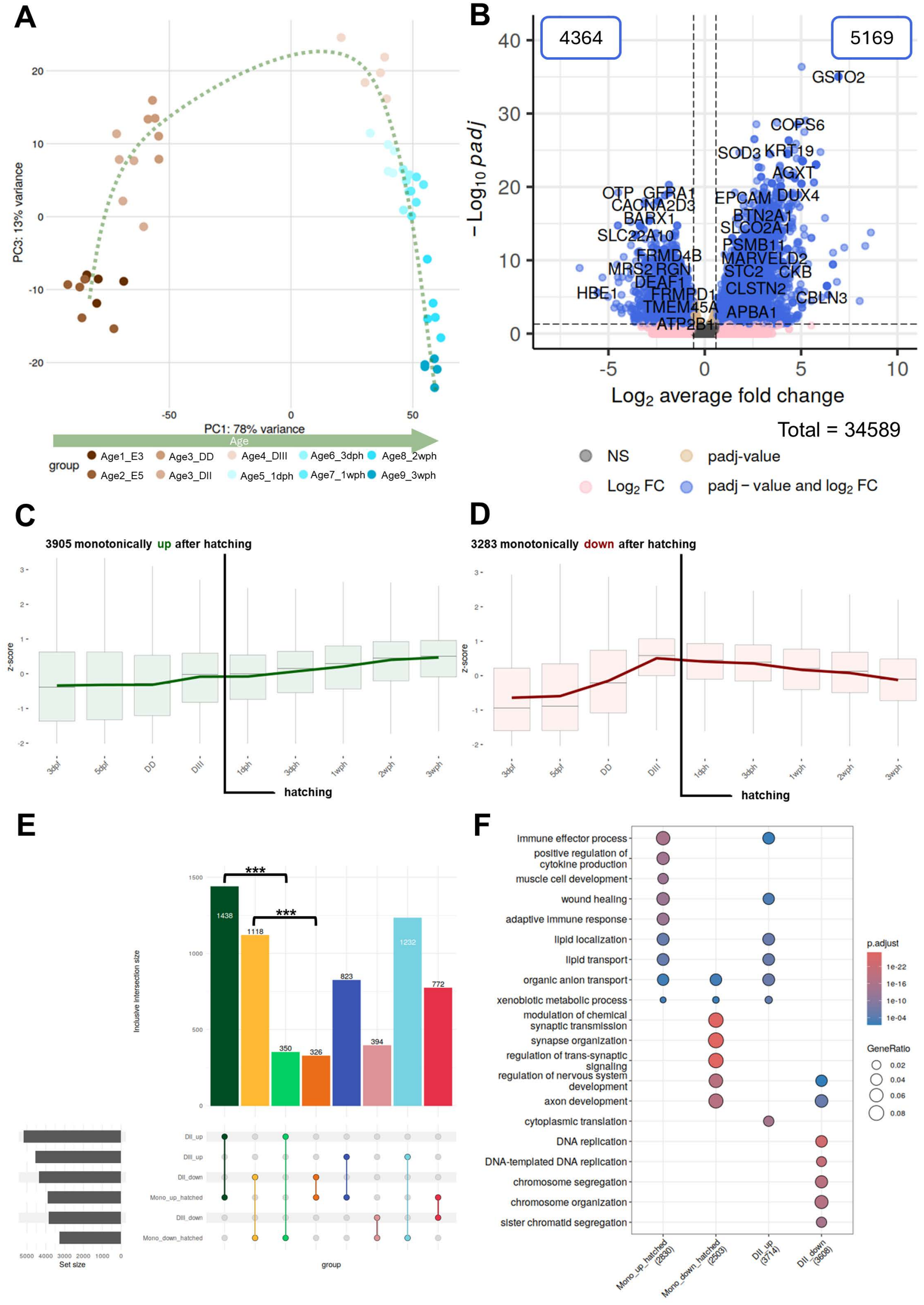
A. PCA of time course RNA-seq data from 3-day embryo to 3-week-old fish. B. Volcano plot showing number of differentially expressed genes in pairwise comparisons DII and DD samples C-D. Plot showing expression of monotonically expressed genes at each stage. Line plot represents mean z-score of expression of all posthatch monotonically expressed genes per stage. Box and whisker plots represent z-scores of gene expression of all genes per stage highlighting the median and quartiloccies. C shows genes monotonically increasing their expression after hatching. D shows genes monotonically decreasing their expression after hatching. E. UpSet plot showing number of DEGs inclusively intersecting between *N. furzeri* DII vs DD RNA-seq comparison, DIII vs L1 and genes monotonically more or less expressed after hatching. F. GO dot plot showing overrepresented terms for DII differentially expressed genes and genes monotonically expressed after hatching.

Differential expression analysis of DII and DD samples, which represent a close midsomite developmental stage detected more upregulated genes (5169) in DII than downregulated (4364) as compared to DD (Fig 2 B), a surprising observation, DII being a stage of developmental arrest.

In *N. furzeri* many genes whose expression change with age follow a monotonic expression pattern so we identified genes monotonically regulated after hatching (Baumgart *et al*., 2014) and detected 3905 genes as monotonically upregulated from 1dph to 3wph and 3282 genes monotonically downregulated from 1dph to 3wph (Fig 2 D).

DII differentially expressed genes were compared with the post-hatch monotonically expressed genes and we detected significantly (p-value < 2.2e-16) more genes with concordant than discordant regulation in DII and after hatching. 1438 genes are upregulated in DII and monotonically increase expression after hatching and 1118 genes are concordantly downregulated. The genes with discordant regulation are 676, of these 350 downregulated and 326 upregulated in DII respectively (Fig 2 E).

At the gene ontology (GO) level, genes concordantly upregulated in DII and after hatching share overrepresentation of terms linked to immune response, wound healing and lipid transport. The only GO terms overrepresented in genes downregulated in DII and monotonically after hatching are regulation of nervous system development and axon development (Fig 2 F).

The same analysis was extended to a dataset covering older ages available from the JenAge project (Baumgart *et al*., 2014, 2016) spanning from 5 wph to 39 wph (Fig S2 A). Genes monotonically regulated in these adult fish samples were identified and compared with both DII differentially expressed genes and the post hatching monotonic genes from this study. Again, the concordantly regulated genes represent the largest three-way intersection set (Fig S2 B). Among these, upregulated genes show overrepresentation of immune response related terms (Fig S2 C) and downregulated genes show overrepresentation of terms related to DNA replication, organization and repair (Fig S2 D).

### Convergent DNA methylation in diapause and aging

Timecourse RRBS data was generated for the same timepoints as the RNA-seq data.

In order to link methylation to gene expression we coupled our RRBS data with a published dataset of open chromatin regions identified via ATAC-seq (Singh *et al*., 2024) because these regions are frequently used as proxies for cis-regulatory regions (Marlétaz *et al*., 2018; Shashikant and Ettensohn, 2019; Louise Smith, Mok and Münsterberg, 2022; Zhang *et al*., 2022; Magri *et al*., 2026).

PCA of the RRBS data shows clustering of same-age samples and a progression of sample clusters along the PC1. DIII samples cluster notably with post-hatch samples (Fig 3 A). Global median methylation decreases monotonically as the fish progress though embryonic development and into maturation. During DII, but not DIII median methylation level increases significantly indicating that DII is specifically associated with DNA hypermethylation. (Fig 3B).

**Figure 3.**
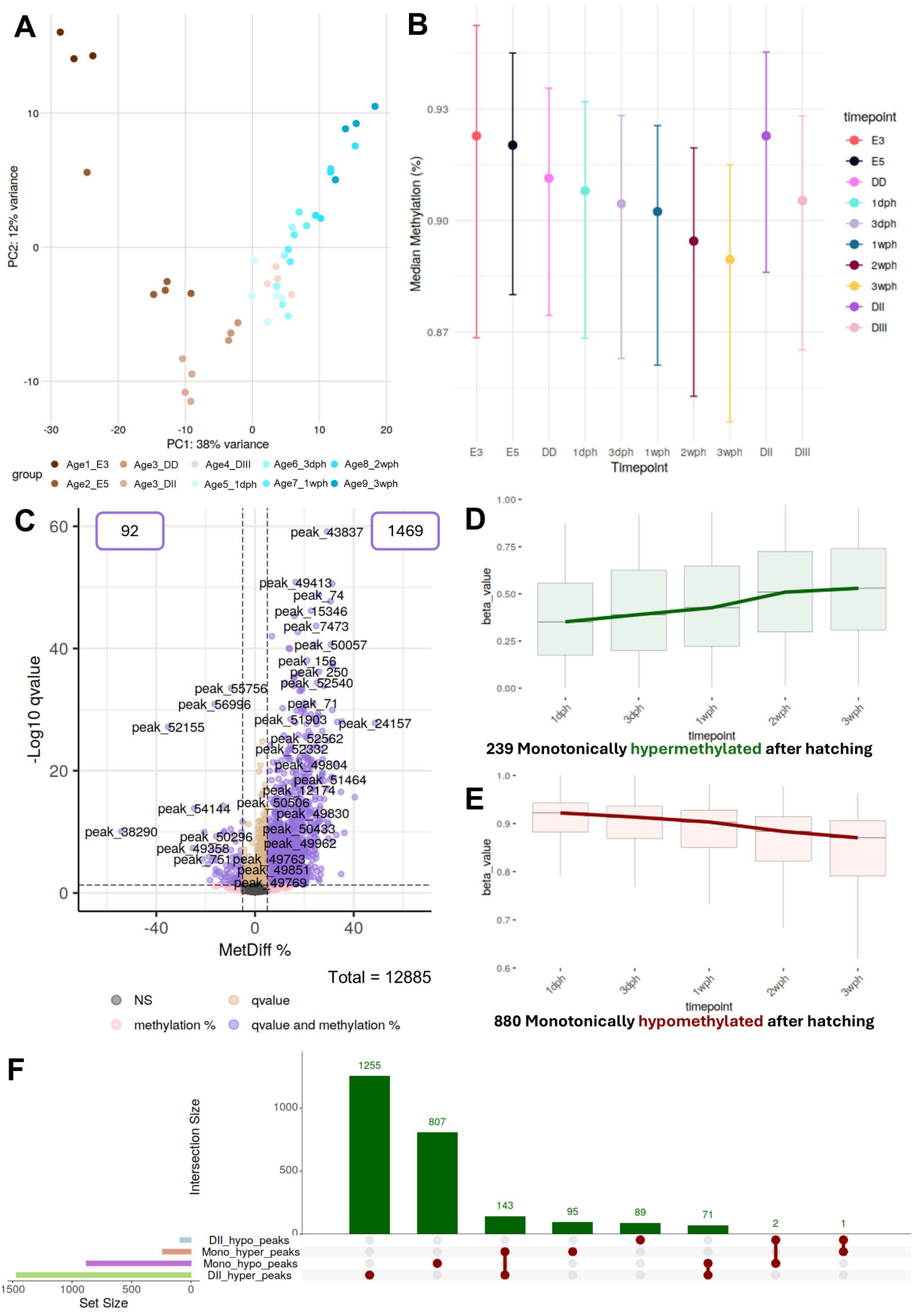
A. PCA of time course RRBS data from 3-day embryo to 3-week-old fish. B. Point plot showing median methylation per sample across shared methylated consensus ATAC-seq peaks. The error bars represent quartiles. C. Volcano plot showing differentially methylated peaks in pairwise comparisons of DII embryos with DD. D. UpSet plot showing number of differentially methylated peaks exclusively intersecting between *N. furzeri* DII vs DD RNA-seq comparison and peaks monotonically more or less methylated after hatching. E-F. Plot showing beta values of monotonically methylated peaks at each stage. Line plot represents mean beta values of all posthatch monotonically methylated peaks per stage. Box and whisker plots represent peaks methylation beta value per stage highlighting the median and quartiles. E is for hypermethylated peaks. F is for hypomethylated peaks.

We performed differential methylation analyses for the ATAC-seq peak regions. Comparing methylation of ATAC-seq peaks in DII vs DD 12885 peaks out of 60359 were methylated and shared between DII and DD. Out of those only 1561 were differentially methylated with the vast majority of the peaks being hypermethylated (1469), as only 92 peaks were hypomethylated out of the 1561 total (Fig 3 C).

We identified peaks monotonically hyper- and hypomethylated in post-hatch maturation. Here, the number of hypomethylated peaks is greater than hypermethylated ones, with 880 and 239 differentially methylated peaks identified respectively (Fig 3 D and E).

Comparing the peaks differentially methylated in DII vs DD with monotonically methylated peaks after hatching revealed that most peaks are differentially methylated in only in one of the peaksets, yet the number of shared hypermethylated peaks (143) is greater than any other peakset overlap. Remarkably, only two hypomethylated peaks were shared between the two datasets indicating that DII and maturation specifically share patterns of age-dependent hypermethylation (Fig 3 F). It should also be noted that sites with monotonically increased CpG methylation start from much lower methylation levels than monotonically hypomethylated sites.

At later post 3 wph stages we identified only seven peaks that are monotonically differentially hypermethylated with age (Fig S3 A). These peaks share LRBA with after hatching monotonically hypermethylated peaks, and ID3 with both after hatching monotonically hypermethylated peaks and DII hypermethylated peaks (Fig S3 B, C, D).

### Multiomic integration strengthens shared molecular signatures between DII and aging

ATAC-seq peaks, representing open chromatin regions, can be used to locate functional regions such as enhancers, which are bound by TF to affect expression of nearby genes. DNA methylation is typically associated with transcriptionally inactive regions of DNA for example by preventing TF binding to methylated regions. Hypermethylated ATAC-seq peaks are therefore expected to be associated with decreased expression of nearby genes. Differential gene expression and DNA methylation information from the same stages was combined to interrogate this relationship.

Each ATAC-seq peak was assigned a target gene via proximity (see Methods). Target genes of differentially methylated peaks lists in DII vs DD and monotonic post-hatching comparisons were overlapped with differentially expressed genes from the same comparisons (Fig 4 A). Accounting for the gene set size, genes downregulated in DII or during posthatch life show larger overlap with peaks hypermethylated under the same conditions and genes upregulated in DII or during posthatch life show larger overlap with peaks hypomethylated under the same conditions(Fig 4 A). This suggests, especially for hypermethylated peaks and downregulated genes, not only a certain level of concordance between gene expression and their proximal peak methylation, but also concordance between DII differentially expressed genes together with potential targets of methylated ATAC-seq peaks and posthatching monotonically expressed genes with genes that are targets for monotonically methylated peaks. 17 genes show four-way concordance, of which 16 are down regulated, i.e. downregulated in DII and monotonically after hatching and also hypermethylated in DII and monotonically after hatching. These genes are *Nfu_g_1_003299, Nfu_g_1_003668, NAT8L, GSX1, GLI3, PTPRN2, UNCX, SOX1, KLHL17, Nfu_g_1_010424, LRBA, ZMIZ1, SOX11, FUT8, HOXB2, TCF7L2.* Only the *MBD2* gene is concordantly upregulated (Fig 4 B and D) and, remarkably, codes for a protein that binds methylated DNA (Wood and Zhou, 2016).

**Figure 4.**
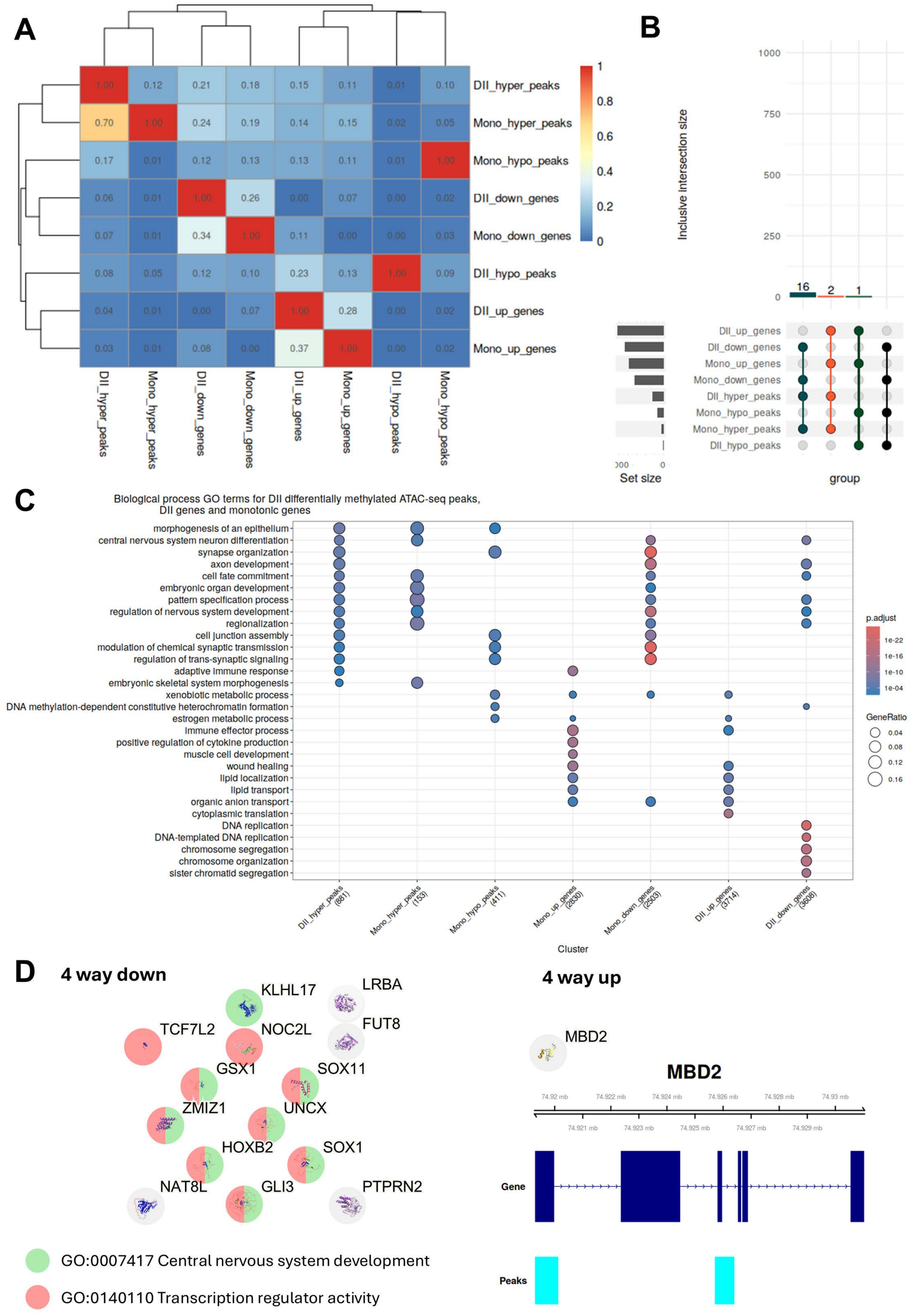
A. Containment heatmap showing similarity between genesets calculated as the intersection between the two genesets (column and row) divided by the size of each geneset (row). B. UpSet plot showing inclusive four way overlap between genesets with concordant regulation from transcriptomic and methylomic analyses. C. GO dot plot showing shared and unique overrepresented terms in seven genesets (genes associated with DII hypomethylated peaks did not show any overrepresented GO terms) representing genes that are differentially expressed in DII or monotonically expressed after hatching as well as genes proximal to differentially methylated or monotonically methylated after hatching ATAC-seq peaks. D. STRING interaction network plots for genes having four-way transcriptomic and methylomic signatures of lower expression in DII and monotonically after hatching (left) and higher expression (right, also showing genome browser gene and ATAC-seq peak tracks for the four way up gene). Selected GO terms for which these genes show overrepresentation are highlighted with color.

At the gene ontology level, a number of GO terms such as cell fate commitment, pattern specification process and regulation of nervous system development are shared among four-way downregulated genes (both transcriptomically and via methylated peaks in DII and monotonically after hatching). Further nervous system development GOs (synapse organization, axon development and central nervous system neuron differentiation) are shared in three-way downregulated genes. There are no GOs shared exclusively among four-way or three-way upregulated genes, possibly due to low number of hypomethylated peaks and proximal genes, but the GO terms shared among genes that are transcriptomically upregulated in DII and monotonically after hatching include immune effector process, wound healing and lipid transport. There are also some uniquely attributed GO terms such as ones related to chromosome organization which belong only to genes less expressed in DII (Fig 4 C). Out of the 16 four-way downregulated genes over a half are transcription factors and most of these play a role in central nervous system development (Fig 4 D). Identifying transcription factor motifs that could be upstream of these 16 four-way downregulated genes reveals that even though the motifs of these genes themselves are not identified in the ATAC-seq peaks associated with them, the motifs show TFs of the same families as the four-way downregulated genes such as SOX and TCF/LEF family (Fig S4).

### Epigenetic aging clocks predict increased biological age in DII

Aging clocks are machine learning models that predict age from high-dimensional molecular data and are considered proxies of biological age (Horvath, 2013; Meyer and Schumacher, 2021; Argentieri *et al*., 2024).

Thus, we have used our RRBS data along with published datasets (Giannuzzi et al., 2024) to build epigenetic aging clocks and we have used these clocks to predict the molecular age of DII and DD samples and compare them.

Namely, the RRBS data generated for this study were combined with previously published data covering all *N. furzeri* post-hatch life stages from hatching to geriatric (Giannuzzi *et al*., 2024). We trained epigenetic aging clocks using different models and different input datasets: ATAC-seq peak based, 1 kb genome window based, individual CpGs and PCA (Fig 5 A and Fig S5).

**Figure 5.**
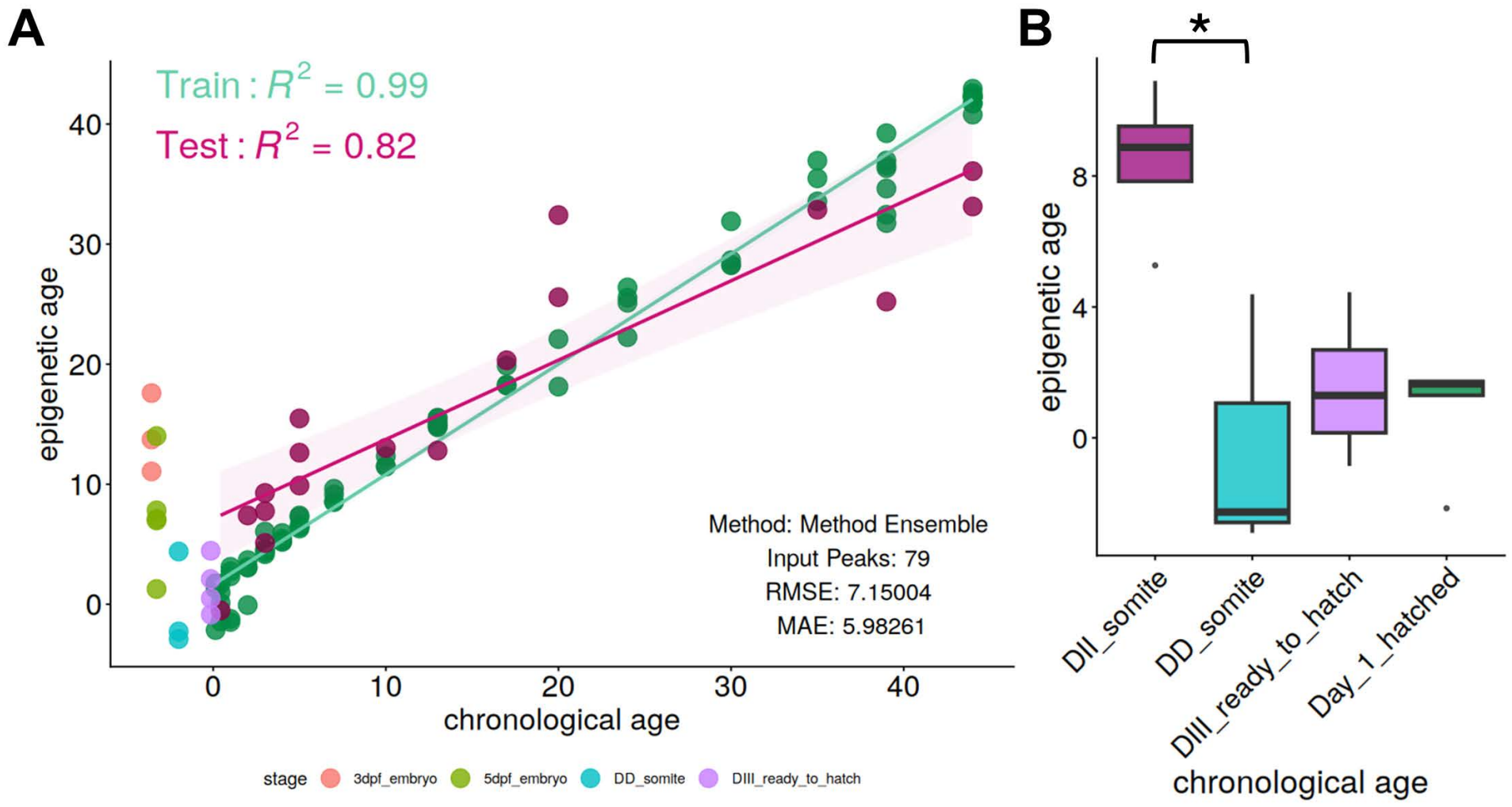
A. Epigenetic clock built using 78 ATAC-seq peaks showing actual age and prediction of the train data set, hold out test data set as well as embryonic data set. B. Box and whisker plots showing age of DII somite, DD somite, ready to hatch DIII and day 1 after hatching samples predicted using the 78 ATAC-seq peak epigenetic clock.

The ATAC-seq peak based clock was built using 79 peaks with highest effect size when assessing association between peaks and age, using an ensemble of models by caret (Kuhn, 2008). This model has an R^2^ value of 0.99 on the training data and 0.82 on the test hold out set as well as a mean absolute error (MAE) of 5.98 weeks (Fig 5 A). We used this model to predict epigenetic ages of DII and DD samples detecting a significantly higher epigenetic age for DII samples (p-value of 0.04378) (Fig 5 B).

The 1 kb genome window based clock has the same R^2^ value of 0.99 on the training data and 0.83 on the test set, with 5.98 weeks MAE (Fig S5 A). This clock predicts higher epigenetic age for DII samples than DD with even higher significance than the ATAC-seq peak based clock (p-value of 0.00006461) (Fig S5 B). This clock was built using 89 top age associated 1 kb genome tiles by FDR and an ensemble of the same model methods as for ATAC-seq peak based clock.

For the CpG clock top 142 FDR-significant CpGs were retained, and the aging clock was built using the elastic net method. The CpG based aging clock 5.87 week MAE and 0.79 R^2^ on the test holdout dataset with 0.94 R^2^ on the training set (Fig S5 C). DII samples are again exhibiting higher epigenetic age than DD samples (p-value of 0.0374) (Fig S5 D).

For the PCA clock principal components were calculated for all the CpGs significantly associated with age post hatching and then filtered to keep only the PCs that explain 95 % of variance. This resulted in 57 PCs that were used to build an epigenetic clock with partial least squares method (pls). This clock has R^2^ on the training dataset of 0.97 and 0.84 on the test dataset and a MAE of 5.98 weeks (Fig S5 E). Like the other three aforementioned clocks, this clock also predicts the DII samples to have significantly higher epigenetic age than DD counterparts (Fig S5 F).

Thus, all our aging clocks consistently predict DII to be epigenetically “older” than DD (Fig 5 B, Fig S5 B, D and F).

## Discussion

### An aging-like molecular state during diapause

Our analyses suggest that DII is a developmental state that shares gene regulation features with age-dependent gene regulation during post-hatching and adult life at both transcriptomic and methylomic level.

Transcriptomic data provide a direct and dynamic gene expression readout in a particular condition, stage, timepoint, tissue or cell-type. Methylomic data, such as those obtained by RRBS, do not allow direct assessment of gene expression. However, specific methylation of open chromatin regions identified by ATACseq are indicative of modulation in gene regulation as these regions are strongly enriched in cis-regulatory elements affecting expression of nearby genes and their methylation is supposed to repress expression (Schwaiger et al., 2022; Marlétaz et al., 2023; Magri et al., 2026).

Our analyses show significant concordant overlaps between DII and post-hatching changes at both transcript and DNA methylation level. Concordance in this sense indicates genes showing concordant directional changes of transcript or methylation levels in DII, maturation (post-hatching until 5 weeks) and aging (5 weeks to 39 weeks). In addition, fourteen genes show both concordant down-regulation and concordant hypermethylation of putative regulatory elements (four-way concordance) with significant overrepresentation of GO terms related to belonging to in CNS development. Concordance across regulation layers becomes more evident when analysing overrepresentation of GO terms among two-way concordant genes, as this approach does not require significant regulation at the single gene level across both datasets. For example, genes down-regulated and genes hypermethylated show concordant overrepresentation of GO terms related to regionalization and cell fate commitment.

To provide independent support for aging-like molecular features of diapause, we generated three novel methylomic clocks based on the dataset of Giannuzzi et al. (2024). All of them suggest that DII has a higher molecular age than their DD counterparts. Each clock uses a different feature: ATAC-seq peaks, end-to-end genomic windows, CpGs and CpG-based principal components (PCs). Also methods the clocks use for prediction differ: elastic net for the CpG clock, partial least square for the PC based clock and ensemble of different methods for ATAC-seq peaks and 1 kb windows. Each of these aging clocks predicts a higher epigenetic age for DII embryos as compared to DD embryos.

These data clearly indicates that aging-like features are associated with DII, yet leaving open the question as to whether epigenetic age would increase further with prolonged time in diapause. DIII samples, that represent *N. furzeri* fish right before hatching, do not on the other hand show a significantly increased epigenetic age as compared to newly-hatched fry, suggesting that this is not a general property of diapause but rather DII is uniquely similar in certain molecular features to aging. The absence of significant molecular age increase in DIII and significantly smaller epigenetic age of newly hatched fry suggests that after DII aging or at least these specific molecular features associated with aging are reversed. Further research will shed light on the mechanisms of diapause II exit and on the molecular machinery involved in aging signature erasure after DII.

### Diapause is an epigenetically controlled active state

Diapause is a quiescent state and methylation analysis shows over 94% of differentially methylated regions at DII compared to DD are hypermethylated, thus one may reasonably expect global downregulation of transcription. On the other hand, differentially expressed genes are almost equally divided between up- and down-regulated. These results are consistent with previous studies (Reichwald *et al*., 2015; Hu *et al*., 2020; Hassan *et al*., 2026) and may reflect either active transcription of selected genes that escape methylation, or differential preservation of transcripts coding for genes necessary for long-term maintenance such as those involved in immunity and lipid transport.

A substantial fraction of concordantly four-way downregulated genes are transcription factors (e.g. SOX1, SOX11, TCF7L2, GLI3, HOXB2, GSX1, UNCX). Some of these downregulated genes are chromatin remodelers such as NOC2L and ZMIZ1. NOC2L is a histone acetylation inhibitor and can therefore inhibit chromatin opening leading to gene silencing. It is also a suppressor of a well known tumor suppressor TP53 which has crucial roles in genome maintenance, cell senescence, apoptosis and more generally in aging (Lu *et al*., 2023). ZMIZ1 is a transcription factor that also remodels chromatin by facilitating chromatin structure conducive to transcription along with other TFs such as MEF2D, P53, NOTCH1 and others (K C *et al*., 2024, 2026). ID3 is a TF and a chromatin remodeler whose regulatory elements are hypermethylated at DII, monotonically after hatching and in aging fish. ID3 promotes chromatin stability and is involved in double-strand break (DSB) repairs (Corte *et al*., 2026) and could be relevant for genome maintenance in diapause and aging. has been shown to be upregulated in *N. furzeri* aging brain (Leggieri *et al*., 2021), however its expression does not follow a monotonic trajectory.

Diapause is associated to DNA hypermethylation, and notably the only four-way up gene is MBD2, which is a chromatin remodeler that binds methylated cytosines, it is a part of the nucleosome remodeling and deacetylase (NuRD) complex and plays a role in formation of heterochromatin (Menafra and Stunnenberg, 2014). In addition, MBD2 localizes to sites of DNA damage and may have a protective role (Sun *et al*., 2016). Some evidence indicates that loss of MBD2 leads to decrease in methylation at regulatory regions (Hainer *et al*., 2016), so its upregulation is consistent with hypermethylation of regulatory regions. Thus, along with NOC2L via P53 and ID3, MBD2 could be important in promoting genome maintenance during diapause and protecting the embryo during diapause.

The importance of chromatin remodelling to maintain embryo integrity is directly demonstrated by the observation that diapause is associated with overexpression of polycomb genes that deposit the histone mark H3K27me3 and knockout of the polycomb component CBX7 impairs survival of diapausing embryos (Hu *et al*., 2020). A relationship between H3K27me3 and DNA methylation is well-described in embryonic stem cells where H3K27me3 usually occurs in unmethylated regions (Brinkman *et al*., 2012; Statham *et al*., 2012). During differentiation, DNA methylation occurs in promoters that were marked with H3K27me3 in embryonic stem cells (Mohn *et al*., 2008) as the result of a possible sequential process by which silencing is initially established by polycomb repressive complexes in early development and is later consolidated by long term by DNA methylation.

All this suggests that diapause is an epigenetically controlled state with DNA methylation playing a key role in this regulation. The epigenetic features of diapause may also allow protective maintenance for the duration of adverse conditions.

### Insulin signalling genes are implicated in killifish diapause and aging

The absence of global transcriptomic downregulation in diapause has been repeatedly observed in diapause-like states of different animals including insects and nematodes (Lecheta *et al*., 2025; Corchado, Selvarasu and Prahlad, 2026).

In *C. elegans* daf-2 mutants show affected insulin signaling and enhanced longevity. Interestingly, the combination of omics datasets in this study also links *N. furzeri* diapause II to insulin signalling. Out of the 16 genes showing signatures of depression in all four datasets (RNAseq and RRBS in in DII and after hatching) at least four are involved in insulin signaling.

*TCF7L2* is a *Wnt* signalling-associated transcription factor that controls insulin expression in the pancreatic islets and is involved in regeneration and susceptibility to type 2 diabetes, as its mutants exhibit elevated blood glucose levels (Loder *et al*., 2008; Facchinello *et al*., 2017). Knockout of *ZMIZ1* transcription factor leads to glucose intolerance and to differences in the expression of β-cell genes including *Ins1*, *Rfx3* and *Nkx6-1*. It is a co-activator of *Notch1, p53* and *Smad3/4* and it has been shown to be implicated in multiple aging related diseases such as type 2 diabetes, Alzheimer’s disease, immune system disorders and various cancers (Alghamdi *et al*., 2022; K C *et al*., 2026). Enzyme *FUT8* that catalyzes α1,6-fucosylation regulates IGF-1/IGF-1R and affects glycoprotein folding and stability. It is also involved in immunity e.g. for T-cell receptor contact with peptide–Major Histocompatibility Complex class II (pMHC-II), and cancer diseases such as melanoma and prostate cancers (Yu *et al*., 2019; Ghirardello *et al*., 2025). IGF-1 inhibition was shown to lead to DII entrance in another killifish species *Austrofundulus limnaeus* (Woll and Podrabsky, 2017). PTPRN2 phosphatase interacts with insulin receptors in pancreatic β-cells and contributes to development of type 1 diabetes. Its hypermethylation is linked to obesity and, interestingly, PTPRN2 deletion induced changes in insulin amount were shown to be associated with age in mice (Torii *et al*., 2018; Lee, 2019; Yasui *et al*., 2024).

Besides these genes that are involved in insulin signaling suggesting similarity between killifish aging and diapause II with nematode daf-2 mutants there are gene ontology terms associated with decreased DNA replication and cell division also are shared between *N. furzeri* DII and *C. elegance* dauer larvae (Corchado, Selvarasu and Prahlad, 2026), suggesting insulin signaling and decreased DNA replication to be features of diapause-like states in convergent evolution.

### Study limitations and strengths

Our study has a number of limitations. Presence of aging-like molecular signatures during diapause II does not demonstrate aging-like degenerative processes in DII embryos and global molecular similarities do not provide direct insights into the possible functional detrimental effects on DII embryo biology. In fact, it is equally possible that aging-like molecular processes occurring in DII are the manifestation of protective gene regulatory mechanisms evolved to support embryo viability through prolonged adverse conditions.

The dataset includes only a single timepoint during DII and does not give insight as to whether there is an accumulation of epigenetic aging-like signatures as DII progresses. To the authors’ knowledge there are no other published *N. furzeri* DII methylation datasets, so further work should resolve the dynamics of DNA methylation during DII and assess whether biological age increases with increasing time in diapause, as it is the case in nematode worms methylomic aging clocks (Totska *et al*., 2025).

The RNA-seq and RRBS datasets cover the same exact timepoints but come from different individual pools, which limits the sensitivity of the analysis. RNA-seq and RRBS data on *N. furzeri* older than three weeks were obtained from public datasets i.e. fish raised in calendar years different from that of the post-hatch dataset generated for this study introducing a potential source of variation. However, the observation that monotonic patterns observed post-hatching to a large extent also show monotonic regulation in these older datasets indicates stability of the molecular signatures and supports usability of the external data for the older life stages of *N. furzeri* in the analyses.

Some of the tools used do not explicitly have resources for *N. furzeri* gene and protein analyses, e.g. STRING-DB or clusterProfiler (Szklarczyk *et al*., 2023; Xu *et al*., 2024), therefore human homologs of *N. furzeri* genes were used throughout to enable GO analyses.

The interpretation of the aging clock results deserves a special caution. The models were all trained on post-hatching samples, thus the prediction of age of embryonic samples involves interpolation outside of the training age range and could represent a systematic prediction error rather than a biological fact. The result of a higher epigenetic age is, however, consistent across models and the approach of extrapolating to embryonic stages aging clocks trained on later time points corresponds to the approach that was used to support the “ground zero” theory of embryonic development (Gladyshev, 2021; Tyshkovskiy *et al*., 2026).

The current study highlights the power of multimodal multiomic approaches in exploring complex biological questions. Combination of RNA-seq and RRBS data allows to obtain independent assessments of similarities of molecular signatures during different stages of the *N. furzeri* life cycle that nonetheless indicate similar patterns between diapause II, maturation and aging in these killifish in the two different omics methods separately and, also, in combination. The concordance of the results from RNA-seq and RRBS suggests robust recovery of the molecular similarities between DII and aging regardless of the type of omic dataset used.

## Acknowledgements

The FLI is a member of the Leibniz Association and is financially supported by the Federal Government of Germany and the State of Thuringia. The Core Facilities and Services of the FLI, namely the FLI Fish Facility and CF Next Generation Sequencing, are gratefully acknowledged for their support. The authors also thank Chiara Giannuzzi, Mario Baugart and Cinzia Caterino for advice and guidance.

## Supplementary Figures

**Figure S2.**
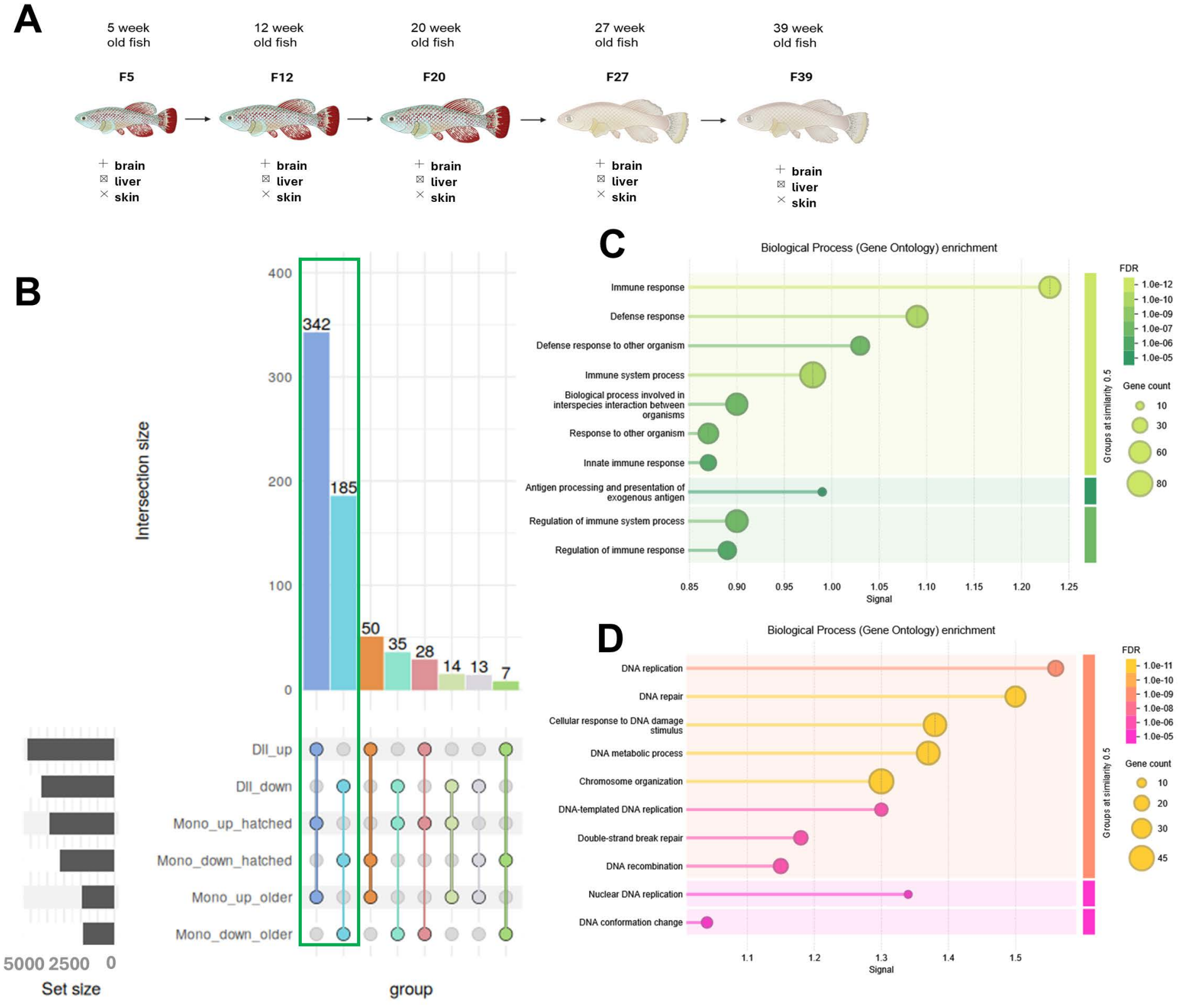
A. Scheme of samples used of the post 5 week JenAge (Baumgart *et al*., 2014, 2016) *N. furzeri* timecourse RNA-seq data. B. UpSet plot showing inclusive four way overlap between genesets with concordant regulation from transcriptomic dataset generated for this study and the JenAge dataset. C. GO overrepresentation plots for genes that are upregulated in DII, monotonically after hatching and in the JenAge dataset. C. GO overrepresentation plots for genes that are downregulated in DII, monotonically after hatching and in the JenAge dataset.

**Figure S3.**
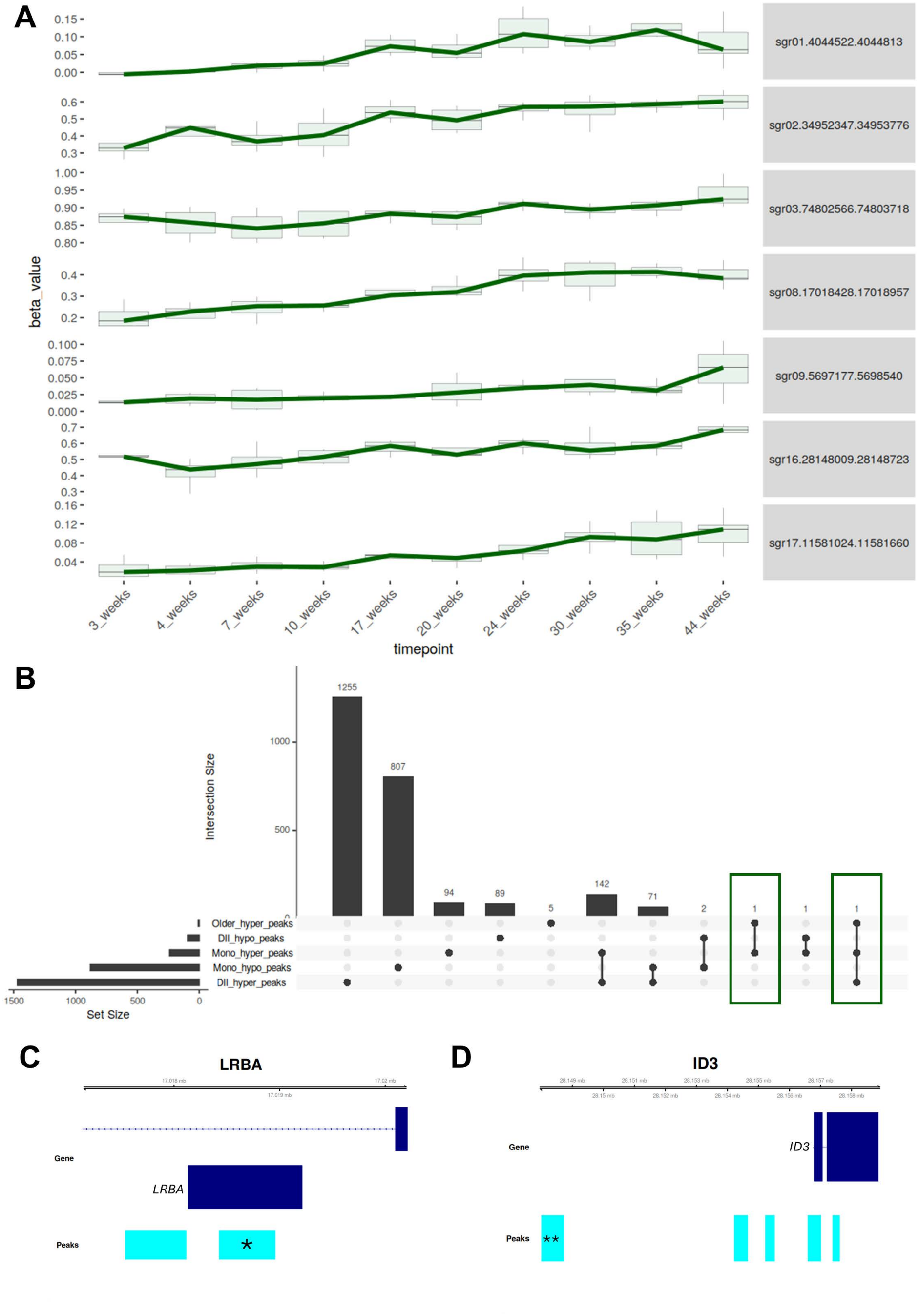
A. Plots showing beta values of monotonically hypermethylated peaks at each stage pear peak. Line plot represents mean beta values of older (3 weeks posthatching and older) monotonically methylated peaks per stage. Box and whisker plots represent peaks methylation beta value per stage highlighting the median and quartiles. B. UpSet plot showing number of differentially methylated peaks exclusively intersecting between *N. furzeri* DII vs DD RNA-seq comparison and peaks monotonically more or less methylated after hatching and older fish(3 weeks posthatching and older). C. Genome browser gene and ATAC-seq peak tracks plot for the gene whose peaks are shared between older post 3 wph fish and posthatching fish data generated for this study. The asterisk indicated the shared peak. D. Genome browser gene and ATAC-seq peak tracks plot for the gene whose peaks are shared between older post 3 wph fish and posthatching fish data generated for this study as well as DII embryos. The double asterisk indicates this shared peak.

**Figure S4.**
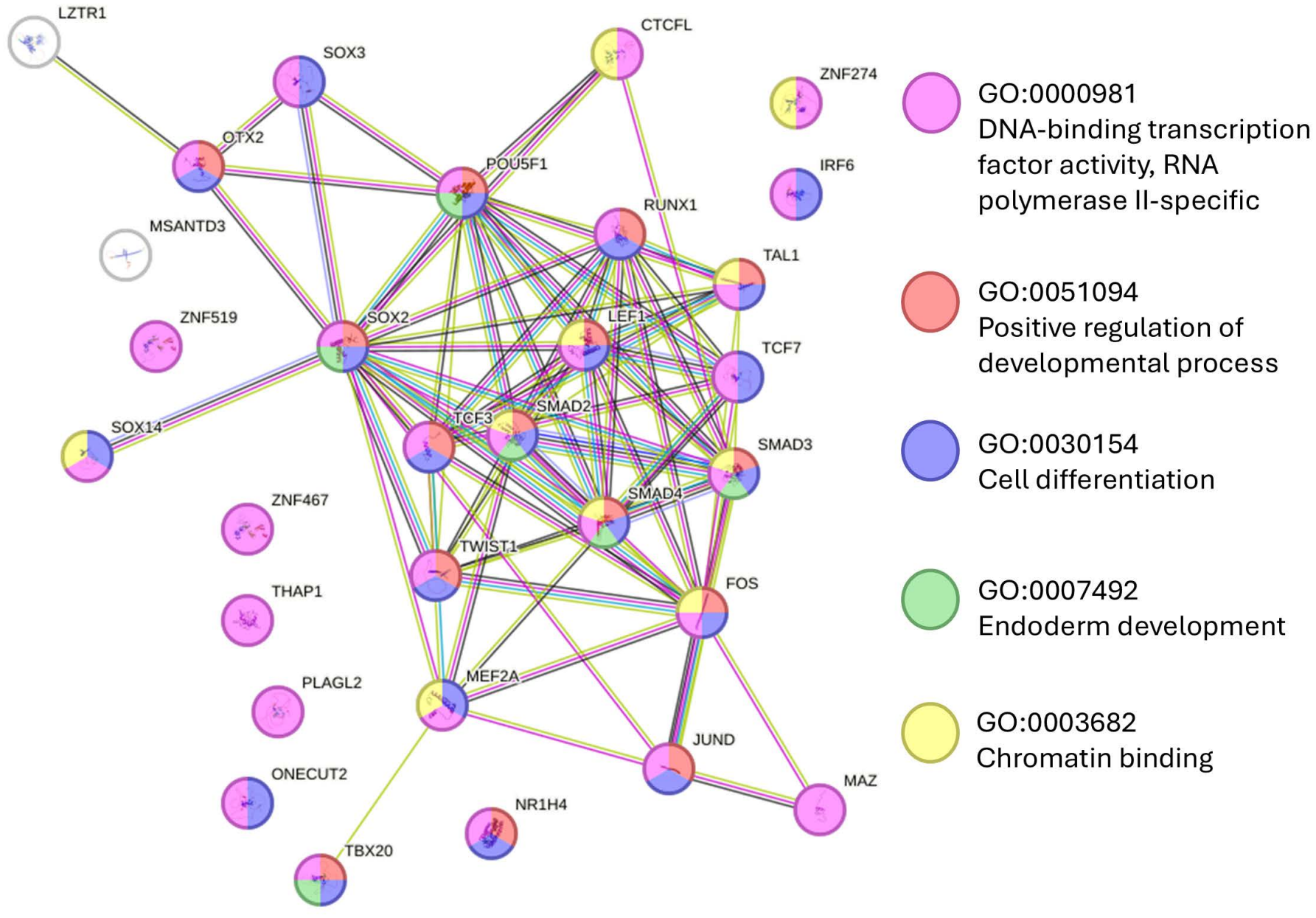
STRING interaction network plots for transcription factors whose motifs were identified in the ATAC-seq peaks associated with genes having four-way concordant transcriptomic and methylomic signatures of gene expression downregulation in DII and monotonically after hatching.

**Figure S5.**
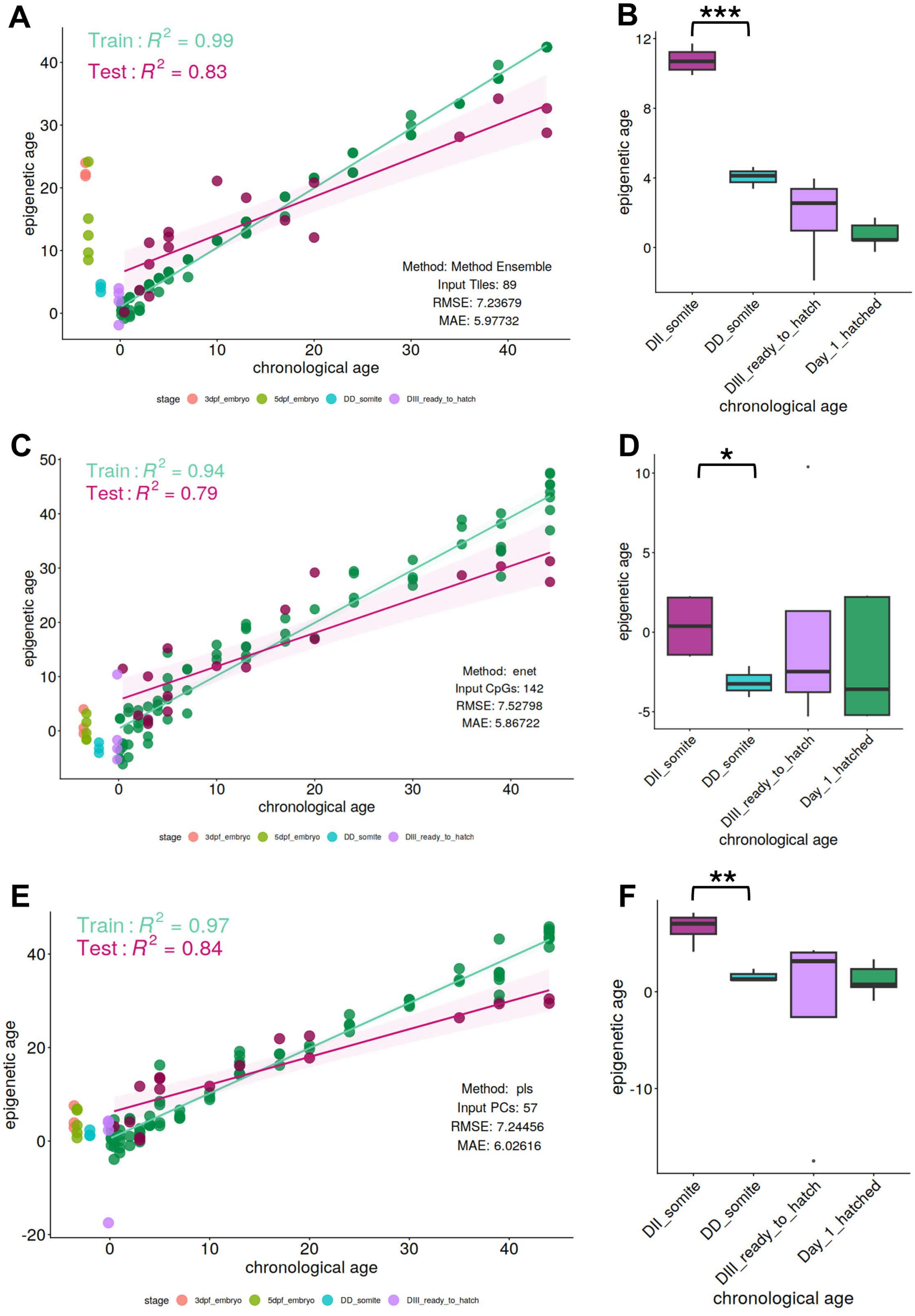
A. Epigenetic clock built using 89 1-kb genome tiles showing actual age and prediction of the train data set, hold out test data set as well as embryonic data set. B. Box and whisker plots showing age of DII somite, DD somite, ready to hatch DIII and day 1 after hatching samples predicted using the 89 1-kb genome tile epigenetic clock. C. Epigenetic clock built using 142 CpGs showing actual age and prediction of the train data set, hold out test data set as well as embryonic data set. D. Box and whisker plots showing age of DII somite, DD somite, ready to hatch DIII and day 1 after hatching samples predicted using the 142 CpG epigenetic clock. E. Epigenetic clock built using 57 principal components (PCs) showing actual age and prediction of the train data set, hold out test data set as well as embryonic data set. F. Box and whisker plots showing age of DII somite, DD somite, ready to hatch DIII and day 1 after hatching samples predicted using the 57 PCs epigenetic clock.

